# Darwinian evolution of an RNA replicator in membraneless compartments

**DOI:** 10.64898/2026.12.01.770522

**Authors:** So Waritani, Norikazu Ichihashi, Ryo Mizuuchi

## Abstract

Sustained evolution of genetic replicators was likely critical to the emergence of life but vulnerable to parasitic replicators that exploit cooperative functions. Compartmentalization can limit parasite amplification by segregating individual replicators, yet primitive cell-like compartments may have been membraneless and thus prone to coalescence and molecular exchange, compromising their genetic identity. Here, we demonstrate long-term Darwinian evolution of a genomic RNA replicator encoding a replicase within liquid–liquid phase-separated droplets. Suppressing short parasitic RNAs prolonged replication for 86 generations, but genomic RNA variants with parasitic phenotypes eventually destabilized the population. Reducing droplet size overcame this instability by strengthening selection for independently replicating genomic RNA, enabling sustained replication and adaptive evolution for more than 250 generations. Our findings highlight the capacity of membraneless compartments to support Darwinian evolution of genetic replicators, underscoring their potential as protocellular structures before the evolution of complex cells.

## Introduction

The emergence of life likely required genetic replicators such as RNA to sustain replication and evolution^1,2^. A major obstacle to this process is the emergence of parasitic molecules that replicate by exploiting cooperative functions to which they do not themselves contribute^3–7^. Such parasites can arise through mutations that disrupt cooperation and may replicate substantially faster by deleting regions unnecessary for replication^6–9^. Compartmentalization can, in principle, suppress parasite amplification by segregating individual genetic molecules and restricting parasites’ access to functional counterparts^3–7^, as demonstrated in theoretical and experimental models of RNA replicators and cell-like structures^10–18^.

Extant cells are bounded by phospholipid membranes, but such structures may not have characterized the earliest forms of cellular organization. Their low permeability restricts the access of enclosed replicators to charged environmental substrates, potentially hindering sustained genetic replication before complex transport systems evolved. More rudimentary compartments with permeable boundaries may therefore have preceded phospholipid-bounded cells^2,6,7,19^. Liquid–liquid phase-separated (LLPS) droplets represent one candidate for such primitive compartments, an idea with roots in Oparin’s proposal nearly a century ago^20^. LLPS can occur through simple biophysical processes such as polymer association or segregation^21,22^. Their membraneless nature facilitates molecular exchange with the environment, while their dense internal phase can selectively enrich genetic and catalytic biomolecules^23–28^. These properties suggest potential roles for LLPS droplets in early genetic evolution.

Darwinian evolution of genetic replicators has been demonstrated in water-in-oil droplets or phospholipid vesicles using DNA or RNA replicators whose replication relied on their encoded polymerases^29–34^. In these systems, sharp oil–water interfaces or phospholipid membranes strongly limited molecular exchange, confining genetic molecules within individual compartments and thereby preventing parasites from taking over the population. In contrast, a previous study of LLPS droplets suggested that the lack of membranes could facilitate droplet coalescence and rapid exchange of genetic contents between droplets, potentially undermining effective segregation of parasites from cooperative replicators^23^. Although a recent study coupled genetic replication to the growth of LLPS droplets^28^, whether membraneless compartments can support Darwinian evolution remains an open question^35^.

Previously, we developed a model RNA replication system within LLPS droplets by combining an artificial genomic RNA replicator, a reconstituted cell-free translation system, and an aqueous two-phase system (ATPS) formed by two segregative polymers^26^. ATPSs have been considered a prebiotically plausible form of LLPS-based compartmentalization^36^. Although these droplets frequently coalesced, they hindered RNA diffusion between droplets, contrary to previous expectations^23^, thereby supporting genomic RNA replication to some extent even in the presence of parasitic RNA^26^.

Here, we tested whether a genomic RNA replicator can undergo long-term evolution within LLPS droplets. By adjusting experimental conditions, we suppressed shortened parasitic RNAs and allowed genomic RNA replication to persist for 86 generations, but the population was ultimately compromised by genomic RNA variants with parasitic phenotypes, indicating imperfect compartmentalization. Nevertheless, reducing droplet size strengthened selection for genomic RNA over parasitic variants, enabling sustained replication and adaptive evolution for at least 250 generations. Thus, membraneless compartments can support long-term Darwinian evolution of a genomic RNA replicator.

## Results

### Prolonged but unstable evolution of an RNA replicator in membraneless compartments

The RNA replicator used here is an artificial single-stranded genomic RNA encoding a catalytic subunit of Qβ replicase, an RNA-dependent RNA polymerase. The genomic RNA was combined with a reconstituted *Escherichia coli* cell-free translation system^37^ and an aqueous two-phase system (ATPS) composed of 1.5 wt% dextran (DEX, 9–11 kDa) and 15 wt% polyethylene glycol (PEG, 20 kDa). In the ATPS, the genomic RNA and most macromolecular components of the translation system spontaneously partition into DEX-rich droplets dispersed in a continuous PEG-rich phase (hereafter DEX droplets)^26^. The genomic RNA replicates through expression of its encoded replicase subunit, which becomes active upon binding to two elongation factors (EF-Tu and EF-Ts) from the translation system (Fig. 1a). RNA replication introduces mutations, generating various RNA variants, including those encoding an inactive replicase. Occasional recombination also generates short parasitic RNAs that lack part of the replicase gene but retain both terminal sequences required for replicase recognition,^32^ allowing them to replicate using replicase translated from other RNAs.

**Fig. 1.**
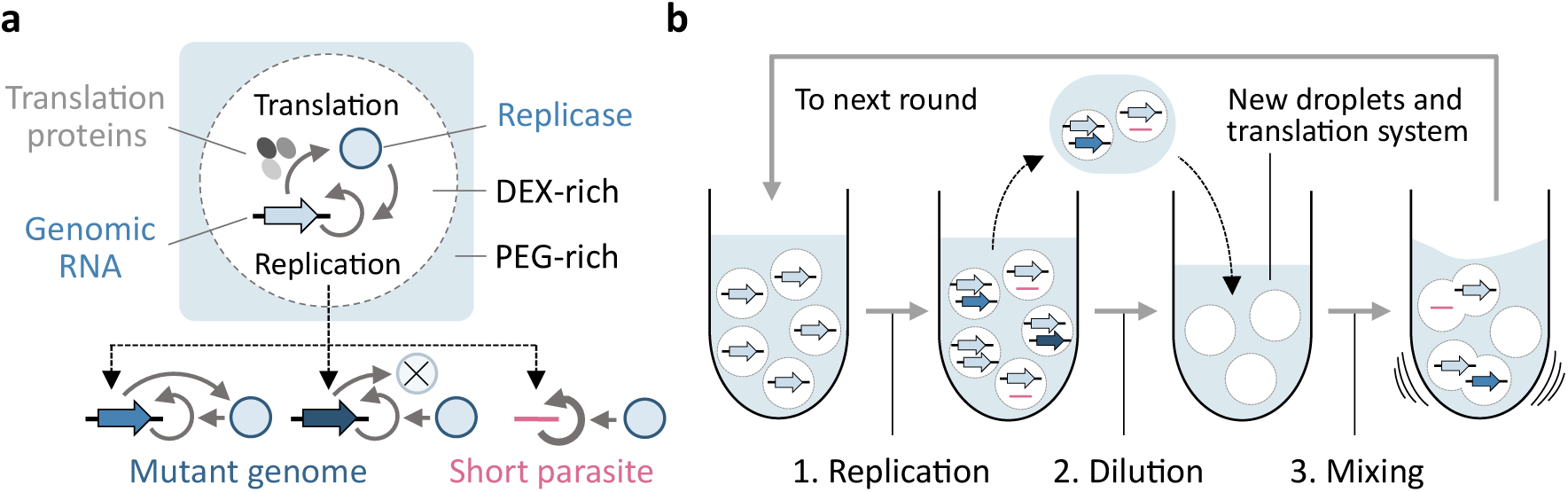
Experimental system for long-term RNA replication in membraneless compartments. **a**, Schematic of the RNA replication system in DEX droplets. The genomic RNA and translation proteins partition into DEX-rich droplets dispersed in a continuous PEG-rich phase. The genomic RNA replicates using the replicase translated from itself, during which random mutations generate various mutant RNAs, including genomic RNA variants that may or may not retain the activity of the encoded replicase and short parasitic RNAs that lack most of the replicase gene. **b**, Schematic of serial transfer experiments using DEX droplets. 1) RNAs were replicated at 37 °C in DEX droplets. 2) DEX droplets were diluted with a fresh droplet mixture containing the translation system but lacking genomic RNA. 3) The droplet mixture was vortexed to induce random droplet fusion and division, redistributing RNA molecules and translation components.

We characterized droplet coalescence and inter-droplet molecular diffusion, both of which could compromise genetic segregation among droplets. The mean droplet diameter increased from 6.7 μm to 8.0 and 10.0 μm after incubation at 37 °C for 2 and 4 h, respectively, with some droplets exceeding 50 μm (“Original” in Supplementary Fig. 1). Fluorescently labeled purified replicase also diffused between droplets over 2 h, although its distribution remained heterogeneous (“Original” in Supplementary Fig. 2). The observed degree of homogenization (H_obs_) exceeded that expected from droplet coalescence alone (H_coa_), indicating a substantial contribution from inter-droplet diffusion. By contrast, H_obs_ for genomic RNA was close to H_coa_, indicating only a limited additional contribution from inter-droplet diffusion.

To test whether the DEX droplets support long-term genomic RNA replication, we performed serial transfer experiments initiated with a previously characterized genomic RNA replicator (HL2-228^32^) (Fig. 1b). Each round comprised (1) RNA replication at 37 °C for 2 h in the DEX droplets, (2) 5- to 20-fold dilution with freshly prepared droplets containing the translation system, and (3) vortexing to redistribute translation components and RNA molecules through droplet fusion and division. After each replication step, the genomic RNA concentration was measured by quantitative PCR after reverse transcription (RT-qPCR) using sequence-specific primers. We simultaneously measured the concentration of previously identified ∼500-nt parasitic RNAs that replicate in the presence of the genomic RNA^32^. Polyacrylamide gel electrophoresis (PAGE) confirmed their presence as a dominant parasite form and supported their estimated concentrations (Supplementary Fig. 3a–c). As a control, RNA replication and 5-fold dilution with the freshly prepared translation system were repeated without DEX droplets.

Without droplets, genomic RNA replication ceased at round 2, while parasitic RNA rapidly appeared and dominated the population, followed by dilution of genomic RNA to below the detection limit (Fig. 2a). With droplets, parasite appearance was slightly delayed but not prevented under the same 5-fold dilution, eventually causing genomic RNA washout (Fig. 2b(i)). A previous study suggested that low overall genomic RNA concentrations could suppress parasitic RNA, whereas uneven RNA distribution among compartments could maintain sufficiently high local concentrations for genomic RNA replication^29^. We therefore increased the dilution to 20-fold and initiated the experiment with a population in which 5% of droplets contained the genomic RNA and 95% did not (Fig. 2b(ii)). As expected, the genomic RNA continued to replicate at low concentrations without notable parasite amplification but was eventually washed out by high dilution. Weaker droplet mixing, expected to maintain a more uneven genomic RNA distribution, likewise failed to sustain replication (Fig. 2b(iii)).

**Fig. 2.**
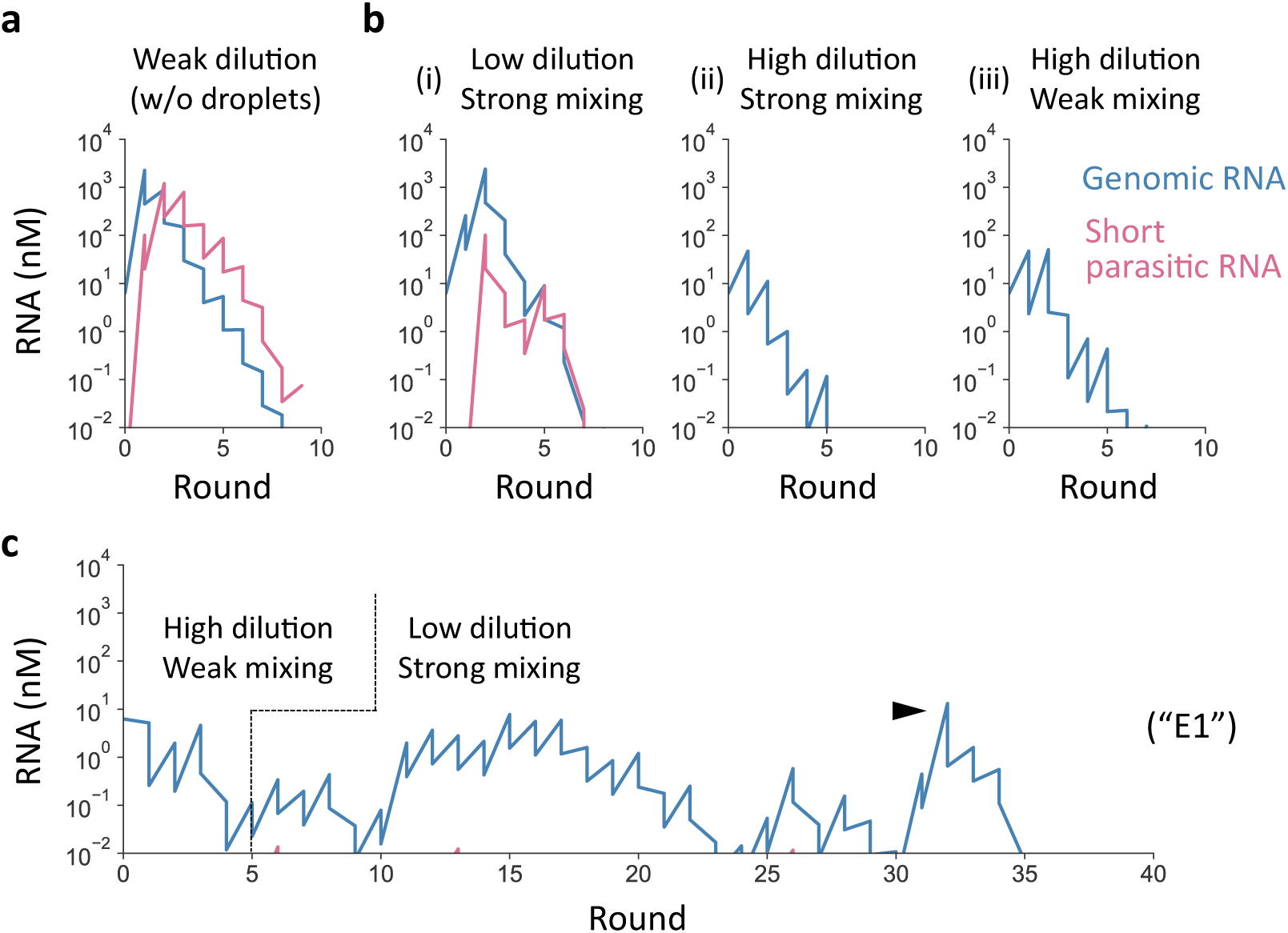
RNA replication dynamics during initial serial transfer experiments. **a**, Concentration changes of genomic and short parasitic RNA in the control serial transfer experiment performed in the absence of DEX droplets, measured by RT-qPCR. A 5-fold dilution was applied. **b**,**c**, Concentration changes of the same RNAs in serial transfer experiments using DEX droplets under different dilution and mixing conditions. Low and high dilutions correspond to 5- and 20-fold dilutions, respectively, whereas weak and strong mixing correspond to vortexing for 5 and 15 s, respectively. Genomic RNA was rapidly diluted out (**b**) or underwent prolonged but unstable replication (**c**). During the low-dilution period in **c**, a 20-fold dilution was applied at round 32 because the genomic RNA concentration became unusually high. The experiment shown in **c** was designated as E1. The arrowhead indicates the round at which genomic RNA sequences were cloned.

Based on these observations, we designed a serial transfer experiment, termed E1, with high dilution (20-fold) and weak mixing (5 s), followed by low dilution (5-fold, except 20-fold at round 32) and strong mixing (15 s) from round 5 onward. Under these conditions, genomic RNA replication persisted until round 34, corresponding to 86 generations (Fig. 2c), while RT-qPCR and PAGE detected only negligible amounts of short parasitic RNA (Fig. 2c and Supplementary Fig. 3d). Switching only one of the dilution or mixing conditions at round 5 did not support persistent genomic RNA replication (Supplementary Fig. 4b–d), and genomic RNA was sometimes lost by stochastic washout even under conditions that otherwise supported prolonged replication (Supplementary Fig. 4e–g). After round 34, the genomic RNA concentration failed to recover in two attempts (Supplementary Fig. 4h), suggesting that the population may have evolved reduced replication ability.

We hypothesized that genomic RNA replication persisted in E1 because the overall concentration remained relatively low (0.01–10 nM). Whereas evenly distributed genomic RNA may fail to initiate replication at very low concentrations (e.g., <1 nM), the initial weak-mixing phase could have maintained sufficiently high local RNA concentrations in some droplets. Using fluorescently labeled genomic RNA, we confirmed that the initial conditions generated such heterogeneity (Supplementary Fig. 5a). We then initiated a serial transfer experiment with droplets mimicking this heterogeneous distribution. Under the low-dilution (5-fold) and strong-mixing (15 s) conditions used in the second phase of E1 (Fig. 2c), genomic RNA replication initiated from an overall concentration of 0.3 nM and continued for 15 rounds at 0.06–20 nM, although the genomic RNA was eventually washed out (Supplementary Fig. 5b,c). In contrast, replication did not initiate from the same overall concentration when the genomic RNA was homogeneously distributed. These results highlight the importance of genomic RNA distribution for long-term replication in DEX droplets.

### Characterization of the evolved RNA population

To understand why genomic RNA replication eventually ceased in E1, we sequenced 30 genomic RNA clones from round 32. The clones contained four mutations on average and diversified into four clusters, C1, C2, C3, and C4, defined by 4, 6, 1, and 1 common mutations, respectively (Fig. 3a,b and Supplementary Fig. 6). These mutations together comprised all mutations detected in at least 10% of the clones, while individual sequences contained 1.9 additional mutations on average. C1–C4 accounted for 16.7%, 10%, 26.7%, and 36.7% of the clones, respectively, together comprising 90% of the population. C2 appeared to have evolved from C1 through the accumulation of two additional mutations. To examine the evolutionary dynamics of these clusters, we measured their concentrations at rounds 18–35 by RT-qPCR using cluster-specific primers, although C1 and C2 could not be distinguished because they share all C1-specific mutations (Fig. 3c). Among the clusters, C3 appeared first, followed by gradual enrichment of C4 until around round 31 and subsequent enrichment of C1 and/or C2, coinciding with the disruption of genomic RNA replication.

**Fig. 3.**
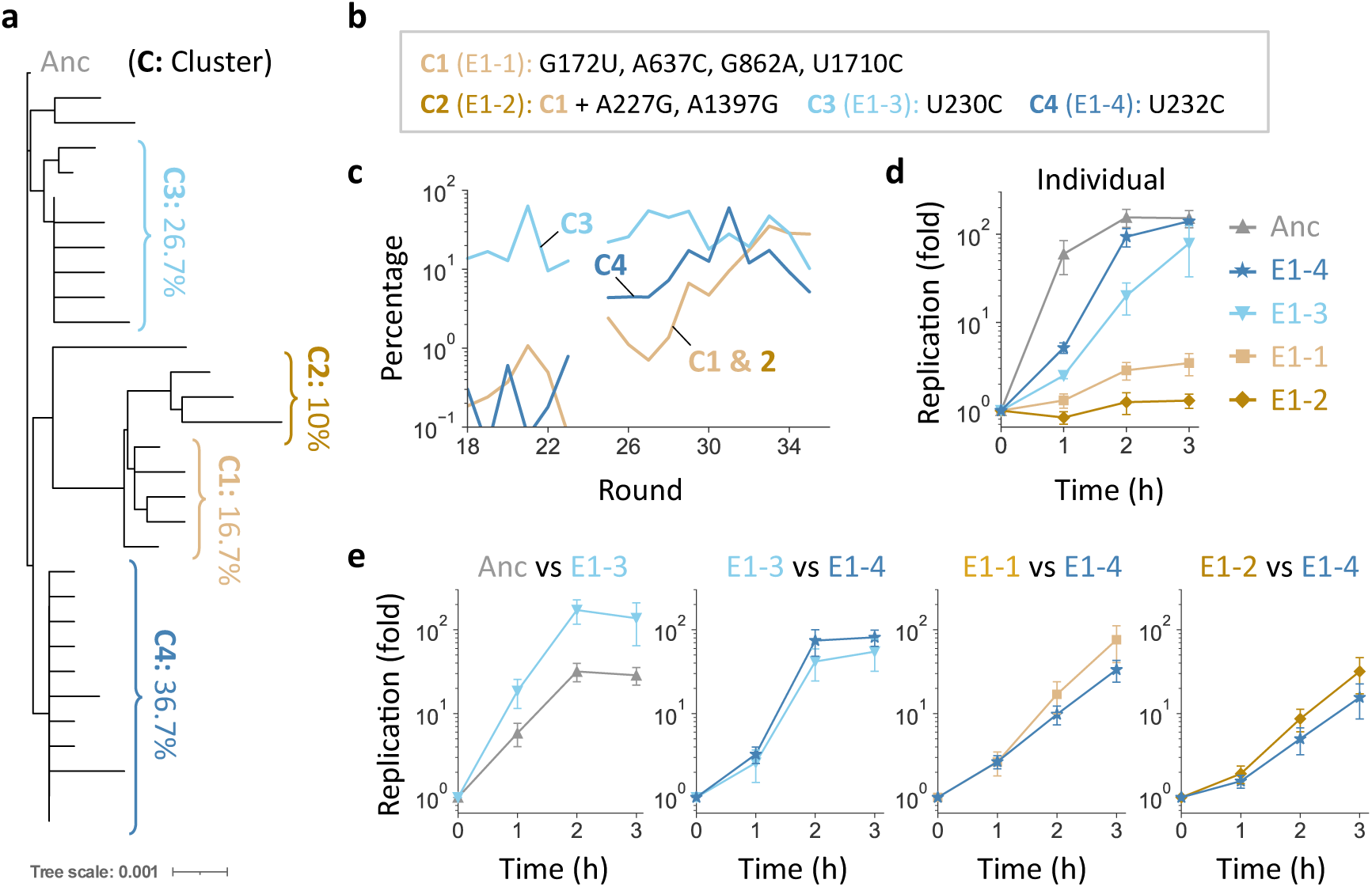
Evolved genomic RNA replicators in E1. **a**, Phylogenetic tree constructed from the ancestral RNA (Anc) and all analyzed genomic RNA clone sequences from E1. Four clusters and their proportions among the clones are indicated. All detected mutations are listed in Supplementary Fig. 6. **b**, Sets of mutations shared by all clones within each cluster. Genomic RNA clones containing only these mutations were constructed as E1-1, E1-2, E1-3, and E1-4. **c**, Changes in the proportions of each cluster within the genomic RNA population, measured by RT-qPCR. C1 and C2 could not be distinguished. **d**,**e**, Translation-coupled replication of individual RNA clones (**d**) or in competition assays using the two selected RNAs indicated above each panel (**e**). Each RNA clone (10 nM) was incubated at 37 °C for 3 h, and RNA replication was quantified by RT-qPCR using sequence-specific primers. The same colors and marker symbols as in **c** were used for each RNA clone. Error bars indicate mean ± SEM (*n* = 3 independent experiments). Data for the other pairwise combinations are shown in Supplementary Fig. 7.

To characterize the individual clusters, we constructed representative RNA clones containing only the cluster-specific mutations: E1-1, E1-2, E1-3, and E1-4, corresponding to C1, C2, C3, and C4, respectively (Fig. 3b). We first tested the translation-coupled replication of each clone and the ancestral RNA (Anc) individually at 37 °C for 3 h. All four evolved clones replicated less efficiently than Anc, particularly E1-1 and E1-2, with E1-2 showing negligible replication (Fig. 3d). All four clones also showed reduced expression of their encoded replicases (Supplementary Fig. 7a,b), partly explaining their reduced replication. To examine the competitive relationships among the clusters, we next performed pairwise competition experiments with the four clones and Anc and measured their replication by RT-qPCR using sequence-specific primers. In contrast to their reduced replication in isolation, all four evolved RNAs showed enhanced replication when competing with Anc (Fig. 3e and Supplementary Fig. 7c). Moreover, the pairwise competitive relationships were consistent with the order of cluster emergence (Fig. 3c): E1-3 replicated better than Anc, E1-4 slightly outperformed E1-3, and E1-1 and E1-2 both replicated better than E1-4 while inhibiting its replication (Fig. 3e). Because E1-1 and E1-2 barely replicated individually (Fig. 3d), these RNAs were essentially parasitic. Both showed similar parasitic behavior toward E1-3 and showed negligible replication when coexisting with each other (Supplementary Fig. 7c). These results suggest that the eventual emergence of the parasitic genomic RNA clusters C1 and C2 disrupted the overall replicator population in E1.

### Small droplets for sustained RNA evolution

The dominance of genomic RNA clusters with parasitic phenotypes suggested that the DEX droplets did not effectively segregate distinct genomic RNAs. More effective segregation could be achieved by reducing the RNA concentration relative to droplet number and applying stronger droplet mixing to promote RNA redistribution among droplets; however, these changes would also hinder the initiation of translation-coupled RNA replication (Supplementary Fig. 5b). We reasoned that reducing droplet size could overcome this trade-off by allowing small numbers of RNA molecules to reach high local concentrations within individual droplets. Increasing the average molecular weight of PEG from 20 to 35 kDa and/or reducing the DEX concentration from 1.5 to 0.75 wt% decreased droplet size (Fig. 4a,b and Supplementary Fig. 1). The modified droplets (“New”) had mean diameters of 3.7 and 5.3 μm before and after incubation at 37 °C for 4 h, respectively, compared with 6.7 μm and 10.0 μm for droplets with the original composition. Inter-droplet molecular transport was similar between the two droplet types; the observed H (H_obs_) exceeded coalescence-dependent H (H_coa_) for replicase but remained close to H_coa_ for genomic RNA (Supplementary Fig. 2). In the new droplets, 0.01 nM Anc initiated translation-coupled RNA replication, whereas it failed to do so in the original droplets (Fig. 4c). At this concentration, a droplet of the measured mean diameter was estimated to contain approximately two genomic RNA molecules, although the mean diameter may be overestimated because droplets below the microscopic detection limit were excluded. Reducing the concentrations of translation proteins, ribosomes, and tRNAs in the new droplets further enhanced Anc replication (Fig. 4c, “New2”), and we used this condition in subsequent experiments.

**Fig. 4.**
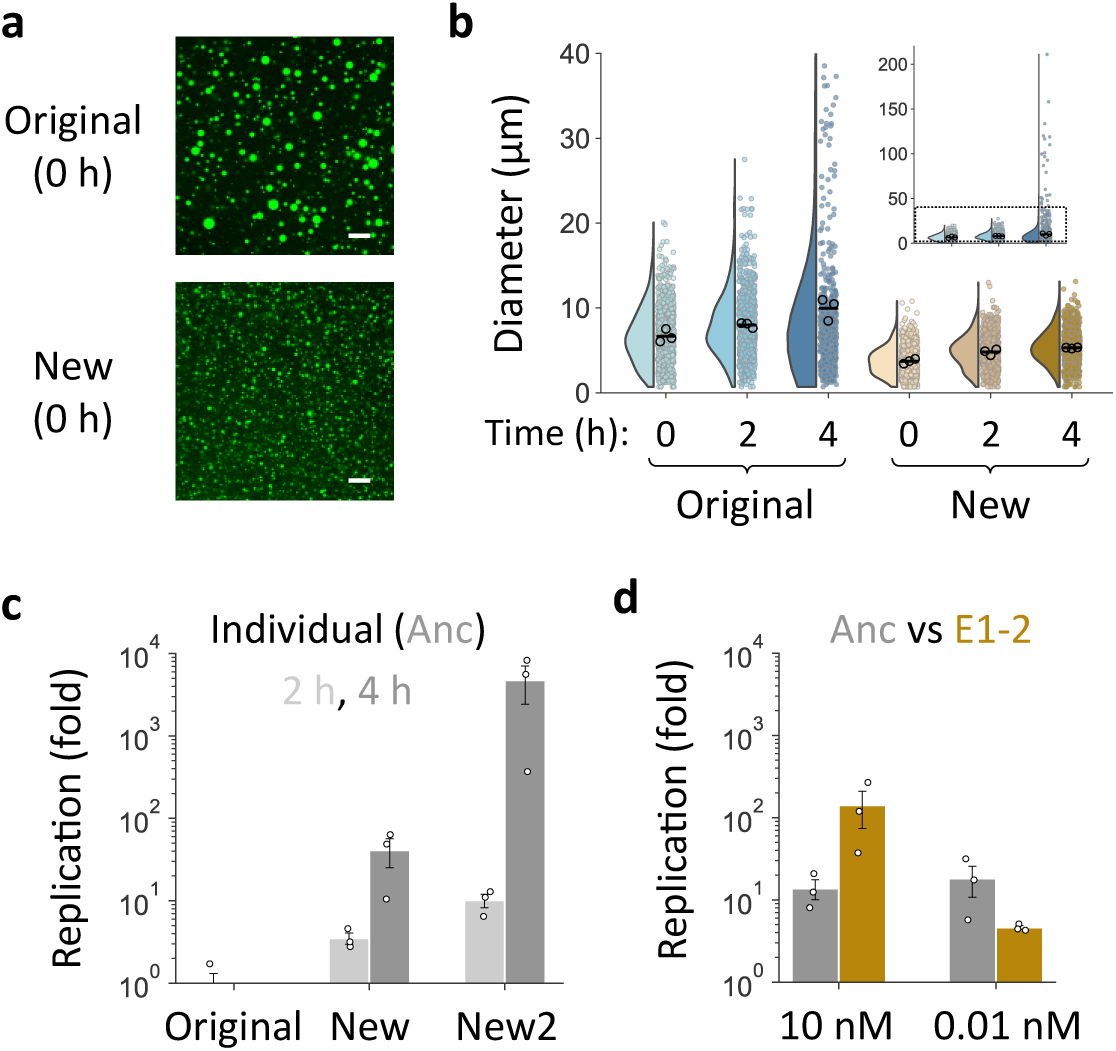
Smaller DEX droplets for efficient compartmentalization. **a**, Representative confocal images of DEX droplets with the original and new DEX and PEG compositions before incubation. DEX droplets contained fluorescein isothiocyanate (FITC)-labeled DEX for visualization. Images after incubation at 37 °C and those of other compositions are shown in Supplementary Fig. 1. Scale bars, 30 μm. **b**, Diameter distributions of the original and new droplets during 4 h incubation at 37 °C. Black open circles indicate mean diameters from three independent experiments; black lines indicate the mean of the three experimental means. A total of 900 droplets (300 per experiment) were randomly sampled, except for the original condition at 4 h (754 droplets). The inset shows the same distribution over a larger diameter range for the original droplet composition; the dotted box represents the range shown in the main panel. **c**, Translation-coupled replication of Anc from 0.01 nM in the original and new droplet compositions. After 2 and 4 h incubation at 37 °C, RNA replication was quantified by RT-qPCR. “New2” indicates reduced concentrations of translation proteins, ribosomes, and tRNA (75%, 75%, and 50%, respectively). Error bars indicate mean ± SEM (*n* = 3 independent experiments, shown as individual data points). **d**, Translation-coupled RNA replication in “New2” droplets using a mixture of Anc and E1-2 at either 10 nM each or 0.01 nM each. After 4 h incubation at 37 °C, replication of both RNAs was quantified by RT-qPCR using sequence-specific primers. Error bars indicate mean ± SEM (*n* = 3 independent experiments, shown as individual data points).

At low total RNA concentrations, smaller droplets may facilitate stochastic segregation of genomic RNA from parasitic variants and thereby confer a competitive advantage on the genomic RNA. To test this possibility, we mixed Anc with E1-2, an evolved genomic RNA with a parasitic phenotype, at high (10 nM each) or low (0.01 nM each) concentrations in the new droplets and incubated them at 37 °C for 4 h. At the high concentration, E1-2 replicated better than Anc, as expected (Fig. 4d). At the low concentration, however, E1-2 replication decreased 35-fold while Anc replication was maintained, resulting in a greater fold increase for Anc than for E1-2 (13-fold versus 4-fold). Thus, the competitive advantage of the parasitic RNA was reduced at low RNA concentrations.

### Sustained evolution of an RNA replicator in membraneless compartments

The reduced competitive advantage of parasitic RNA in the new DEX droplets prompted a second serial transfer experiment, termed E2 (Fig. 1b). The incubation time for RNA replication was initially 4 h and shortened to 2 h from round 32 to increase selection stringency. Dilution was mostly 10- or 50-fold, keeping the genomic RNA concentration below 10 nM after dilution, but was reduced to 5-fold toward the end of the experiment to collect the RNA population. Mixing was performed for 120 s throughout the experiment. We applied higher dilution and stronger mixing than in E1, reasoning that efficient RNA redistribution into freshly prepared droplets would not substantially inhibit RNA replication in the smaller droplets. Accordingly, the initial droplet population was prepared without intentionally generating a heterogeneous RNA distribution.

Starting with 0.001 nM ancestral genomic RNA (Anc), genomic RNA replication continued for more than 50 rounds, corresponding to more than 250 generations (Fig. 5a). In contrast to E1, replication persisted without stochastic loss, although the RNA concentration dropped substantially around rounds 11, 35, and 46, at which points lower dilution was required to prevent population loss (Supplementary Fig. 8). Short parasitic RNA was reliably detected only around round 43, when the genomic RNA concentration was relatively high (Fig. 5a and Supplementary Fig. 3g). These results demonstrate that the new droplets can support long-term genomic RNA replication.

**Fig. 5.**
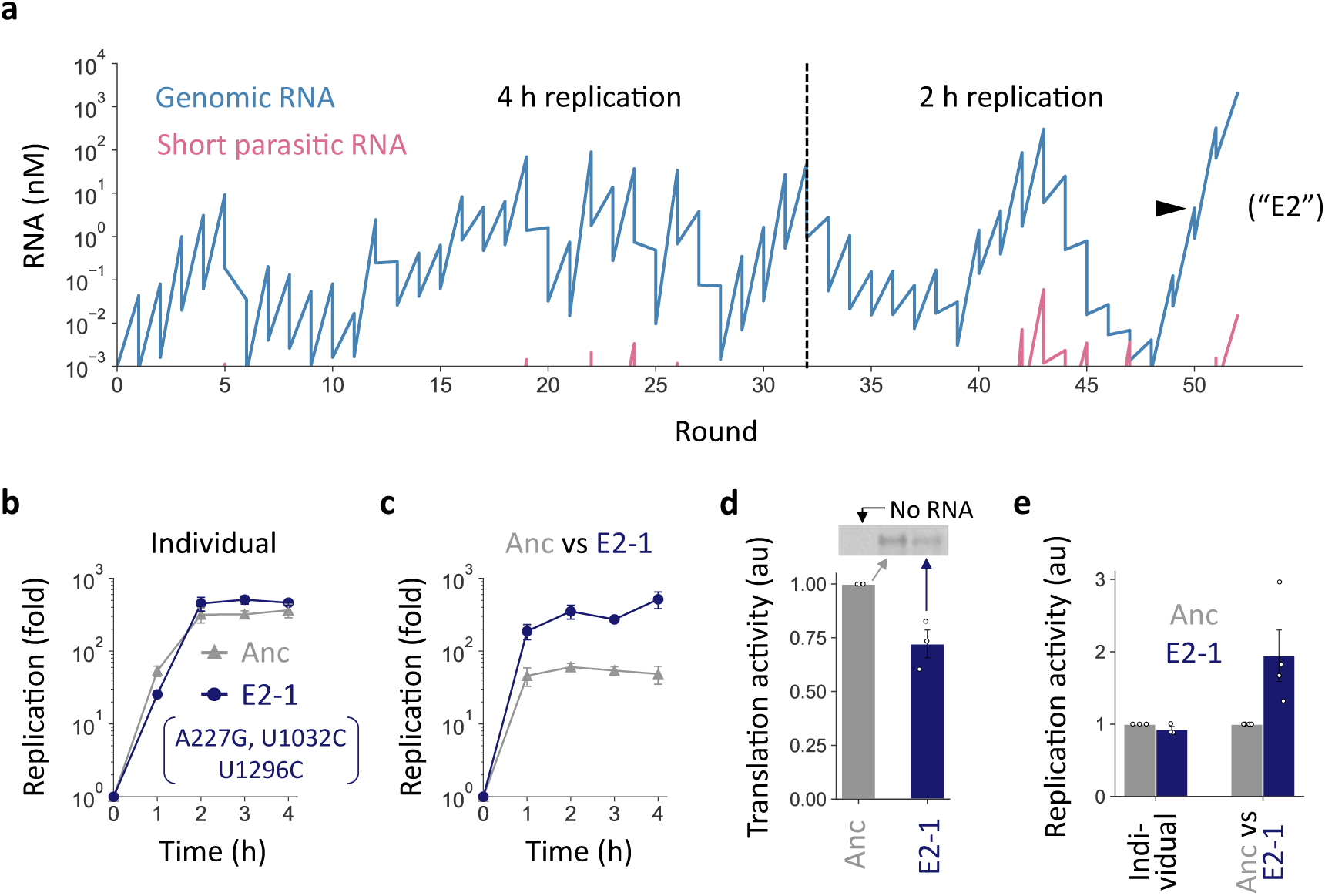
Sustained evolution of the genomic RNA replicator in membraneless droplets. **a**, Concentration changes of genomic and short parasitic RNA in the “New2” DEX droplets (experiment E2), measured by RT-qPCR. The incubation time for RNA replication was shortened from 4 h to 2 h from round 32. The dilution was 10- or 50-fold except after round 45 (5-fold), whereas the mixing duration was 120 s throughout the experiment. **b**,**c**, Translation-coupled replication of Anc and E2-1 tested individually (**b**) or in a competition assay containing both RNAs (**c**). Each RNA clone (10 nM) was incubated at 37 °C for 4 h, and RNA replication was quantified by RT-qPCR using sequence-specific primers. Error bars indicate mean ± SEM (*n* = 3 independent experiments). **d**, Translation activity of E2-1 relative to Anc, measured as the amount of synthesized replicase subunit. Translation level was analyzed by SDS-PAGE, as shown above the bar plot, after incubation of each RNA clone (300 nM) at 37 °C for 2 h with fluorescently labeled lysine tRNA. UTP was excluded to preclude RNA replication. Error bars indicate mean ± SEM (*n* = 3 independent experiments, shown as individual data points). **e**, Replication activity of E2-1 relative to Anc, measured as RNA replication by purified replicase. Each RNA clone (10 nM) was replicated separately (“Individual”) or together (“Anc vs E2-1”) with purified ancestral replicase (1 μM) at 37 °C for 2 h, and RNA replication was quantified by RT-qPCR using sequence-specific primers. Streptomycin was included to preclude translation. Error bars indicate mean ± SEM (*n* = 3–4 independent experiments, shown as individual data points).

To examine genomic RNA evolution, we sequenced 22 genomic RNA clones from round 50 (Supplementary Fig. 9a). The clones contained 4.7 mutations on average, including three mutations (A227G, U1032C, and U1296C) shared by all clones. A227G was located in the 5′ UTR, whereas U1032C and U1296C were synonymous and therefore preserved the amino acid sequence of the encoded replicase. Population-level Sanger sequencing at rounds 30, 41, and 50 revealed sequential accumulation of the three mutations (Supplementary Fig. 9b). A227G was fixed before round 30, followed by U1296C between rounds 30 and 41 and U1032C between rounds 41 and 50; no other mutation reached 50% frequency at any of these rounds. Similarly, no other mutation was detected in more than 10% of the clones, indicating the evolution of a single major genomic RNA lineage, unlike the substantial diversification observed in E1 (Fig. 3a,b and Supplementary Fig. 6). Neither U230C nor U232C, which define C3 and C4 in E1, respectively, was enriched, consistent with the reduced translation-coupled replication of E1-3 and E1-4 (Fig. 3d).

To characterize the evolved genomic RNA, we constructed E2-1, an RNA clone containing only the three fixed mutations. Anc and E2-1 showed similar translation-coupled replication dynamics when tested individually at 37 °C for 4 h (Fig. 5b). In contrast, in a competition assay containing both RNAs, E2-1 showed approximately 10-fold greater replication than Anc (Fig. 5c). Thus, E2-1 acquired a competitive advantage over Anc without reducing its ability to replicate independently. Although these experiments were performed without DEX droplets, corresponding experiments in droplets showed similar trends (Supplementary Fig. 10).

To further examine the competitive advantage of E2-1, we decoupled translation and replication. E2-1 showed slightly lower expression of its encoded replicase than Anc after 2 h (Fig. 5d). We then assessed RNA replication with externally supplied purified replicase while precluding translation. The ancestral replicase was used for both RNAs because E2-1 harbors no non-synonymous mutations. When tested individually, Anc and E2-1 showed similar replication after 2 h; when mixed, however, E2-1 showed approximately twofold greater replication than Anc (Fig. 5e). This enhanced replication of E2-1 in the presence of Anc could explain its competitive advantage during translation-coupled RNA replication (Fig. 5c).

## Discussion

Membraneless compartments have been proposed as candidate protocells, but whether they can support Darwinian evolution of molecular replicators has remained unclear. Here, we demonstrate Darwinian evolution of an RNA replicator within such LLPS droplets. These droplets can segregate genomic RNA but undergo frequent coalescence and allow macromolecular exchange, weakening genetic segregation among compartments (Supplementary Figs. 1 and 2). Nevertheless, suppression of short, fast-replicating parasites, a well-recognized challenge in prebiotic evolution^7,13,14^, was possible at relatively low genomic RNA concentrations. Replication in E1 was therefore prolonged but remained unstable (Fig. 2c and Supplementary Fig. 4), and genomic RNA variants with parasitic properties eventually emerged and dominated the population (Fig. 3). This instability was overcome in E2; reducing droplet size enabled genomic RNA replication from lower concentrations and increased resistance to parasitic genomic variants (Fig. 4c,d), thereby supporting long-term replication and adaptive evolution without reducing the ability of genomic RNA to replicate independently (Fig. 5). These results highlight the potential of membraneless compartments to serve as protocells before the evolution of complex cellular structures.

Intriguingly, short parasitic RNAs were rarely detected during either E1 or E2 (Figs. 2c and 5a), although they rapidly dominated the population when genomic RNA replicated at high concentrations (Fig. 2b(i)). Previously identified short parasitic RNA sequences suggest that they can arise through non-homologous RNA–RNA recombination that generates apparent internal deletions of genomic replicators^32,38^. Such recombination can occur either intermolecularly or intramolecularly^38–40^, while the former pathway may be less frequent at lower RNA concentrations^39^, potentially contributing to the rarity of short parasitic RNAs during the transfer experiments. Similar suppression of short parasitic RNAs at low RNA concentrations was previously observed in water-in-oil droplets^29^. In E2, short parasitic RNA was transiently detected around round 43 but failed to dominate the population, possibly because population-level replication was constrained at this stage (Fig. 5a). The rarity of short parasitic RNA in E2 was unlikely to reflect evolved resistance of genomic RNA through changes in template recognition by the encoded replicase^32^, as none of the fixed mutations altered the amino acid sequence of the replicase.

The single mutations defining C3 and C4 in E1, U230C and U232C, respectively, did not become enriched in E2. Given the high mutation rate of Qβ replicase (previously estimated at 4 × 10^-4^ per nucleotide^41^), the large RNA population size (e.g., ∼10^9^ molecules at 1 nM), and an average of 1.7 non-fixed mutations per clone (Supplementary Fig. 9), both mutations likely arose repeatedly during E2. Because E1-3 and E1-4 both showed reduced ability to replicate independently despite their competitive advantages (Fig. 3d,e and Supplementary Fig. 7), the smaller droplets in E2 may have imposed stronger selection for independent replication, thereby preventing variants with such parasitic phenotypes from dominating the population.

If membraneless compartments represented an early form of cellular organization, a transition to membrane-bound cells must have occurred during subsequent evolution. Previous studies have demonstrated simple biophysical mechanisms that induce lipid membrane formation at LLPS droplet interfaces^42–44^. Alternative peptide- or protein-based membranes are also conceivable as primitive cellular boundaries^45,46^. Although potentially disadvantageous for substrate uptake, such membranes could limit compartment coalescence and molecular exchange, thereby providing a selective advantage through more effective segregation of genomic molecules from parasitic variants. Our system provides a suitable platform to test such evolutionary transitions, for example, by comparing replicator evolution in the presence and absence of membranes and asking whether replicators can evolve to contribute to membrane formation. Such experiments could help delineate plausible pathways of protocell evolution.

## Materials and Methods

### Preparation of RNA

A plasmid encoding HL2-228 (Anc) was obtained in a previous study^32^. The other plasmids encoding E1-1, E1-2, E1-3, E1-4, and E2-1 were obtained by cloning as described below and, where necessary, site-directed mutagenesis. From each plasmid, a DNA fragment containing the target RNA sequence was amplified by PCR, digested with SmaI (Takara), and subjected to *in vitro* transcription using T7 RNA polymerase (Takara). To obtain Cyanine 3 (Cy3)-labeled HL2-228, transcription was performed in the presence of Cy3-labeled UTP (PerkinElmer). The transcribed RNA was purified using the RNeasy Mini Kit (Qiagen) after digestion of the remaining DNA with DNase I (Takara).

### Preparation of DEX droplets with the RNA replication system

Dextran (DEX, 9–11 kDa, Sigma-Aldrich) and polyethylene glycol (PEG, 20 kDa or 35 kDa, Sigma-Aldrich), for which the indicated molecular weights represent average values, were dissolved in water to prepare 40 wt% stock solutions. DEX was first mixed with a reconstituted translation system (Supplementary Tables 1 and 2) and RNA, followed by the addition of PEG. The final concentrations were 1.5 wt% or 0.75 wt% DEX and 15 wt% PEG. The mixture was stirred using a hand mixer (Pencil Mixer DX, AZ ONE) at 7,000 rpm for 5 s on ice to generate DEX-rich droplets dispersed in a continuous PEG-rich phase.

### Serial transfer experiment

For round 1, an initial DEX droplet mixture containing the RNA replication system was prepared as described above. In some experiments, the initial droplets were prepared by diluting an aliquot of the droplet suspension 20- or 400-fold with fresh droplets lacking genomic RNA by gentle mixing. The droplets were incubated at 37 °C for 2 or 4 h to induce RNA replication coupled with the translation of the encoded replicase. After incubation, an aliquot of the droplets was diluted with a fresh DEX droplet mixture lacking genomic RNA, prepared as described above. The droplet mixture was shaken on a vortex mixer (Vortex Genie 2, Scientific Industries) at 2,700 rpm for 5, 15, or 120 s at room temperature immediately before initiating the next round. In the control experiment without DEX droplets, the RNA replication system was prepared simply without DEX or PEG but with increased concentrations of translation proteins (Supplementary Table 1), and the replication and dilution steps were repeated in the absence of DEX droplets.

To determine the concentrations of genomic RNA and short parasitic RNA, an aliquot of the droplet mixture after each replication step was diluted 10,000-fold with 1 mM EDTA and subjected to RT-qPCR using the One Step TB Green PrimeScript PLUS RT-PCR Kit (Takara), primers specific to genomic RNA or short parasitic RNA (Supplementary Table 3), and a QuantStudio 3 Real-Time PCR System (Thermo Fisher Scientific). Serial dilutions of HL2-228 and PL2-228^32^ were used to generate standard curves for genomic RNA and short parasitic RNA, respectively. In some serial transfer experiments, short parasitic RNA concentrations were also determined by native PAGE. Samples from the experiment without DEX droplets were directly subjected to 8% PAGE in 1 × TBE buffer, whereas RNA samples (50 ng total RNA, mostly rRNA) from DEX droplets were electrophoresed after purification using the RNeasy Mini Kit (Qiagen). Fluorescence intensities of bands corresponding to short parasitic RNAs and a dilution series of a standard parasitic RNA (s222^47^) were quantified using ImageJ (NIH) after staining with SYBR Green II (Takara) and visualization using a FUSION SOLO 6S EDGE system (Vilber-Lourmat).

### Sequence analysis

RNA samples were obtained from serial transfer experiments as described above. Genomic RNAs were then reverse-transcribed using PrimeScript Reverse Transcriptase (Takara) and PCR-amplified using KOD FX DNA polymerase (Toyobo) with the primers listed in Supplementary Table 3. The PCR products were cloned into the pEX-A2J2 vector using In-Fusion Snap Assembly Master Mix (Takara) and transformed into *E. coli* DH5α Competent Cells (Takara). After transformation, plasmids from randomly selected colonies were isolated, and the regions corresponding to genomic RNAs were analyzed by Sanger sequencing at Eurofins Genomics using the primers listed in Supplementary Table 3. PCR products amplified from RNA samples in E2 at rounds 30, 41, and 50 were also analyzed by Sanger sequencing. A phylogenetic tree was generated from the sequences of RNA clones obtained in E1 using the neighbor-joining method in MEGA12^48^ with default parameters and visualized using Interactive Tree Of Life (iTOL)^49^.

### Measurement of cluster concentrations in E1

To measure cluster concentrations in E1, an aliquot of the droplet mixture from each round was diluted 10,000-fold as described above, and plus-strand RNAs were first reverse-transcribed using PrimeScript Reverse Transcriptase (Takara) and the cluster-specific reverse primers (Supplementary Table 3). The reaction mixture was then subjected to qPCR using TB Green Premix Ex Taq II (Tli RNaseH Plus) (Takara) and the cluster-specific forward and reverse primers.

### Translation-coupled RNA replication experiments

One or two genomic RNA clones were incubated at 37 °C for the indicated times in the translation system. After incubation, RNA concentrations were measured by RT-qPCR as described above using the sequence-specific primers (Supplementary Table 3). In competition assays using two genomic RNA clones, plus strands were reverse-transcribed and then subjected to qPCR using the sequence-specific primers, as in the measurement of cluster concentrations.

### Analysis of protein translation

A genomic RNA clone (300 nM) was incubated at 37 °C for 2 h in the translation system containing fluorescently labeled lysine tRNA (FluoroTect GreenLys tRNA, Promega), in the absence of UTP to preclude RNA replication. After translation, an aliquot was treated with 0.1 mg/mL RNase A (Qiagen) at 37°C for 15 min to digest the remaining fluorescently labeled tRNA. The reaction mixture was then incubated at 95 °C for 4 min in 50 mM tris(hydroxymethyl)aminomethane hydrochloride (Tris-HCl, pH 7.4), 2% sodium dodecyl sulfate (SDS), 0.86 M 2-mercaptoethanol, and 10% glycerol, and subjected to 10% SDS-PAGE. Fluorescence intensities of bands corresponding to the synthesized replicase subunits were quantified using ImageJ (NIH) after visualization using the FUSION SOLO 6S EDGE system (Vilber-Lourmat).

### Analysis of RNA replication by the purified Qβ replicase

Qβ replicase encoded by HL2-228 was purified in a previous study^32^. Genomic RNA (10 nM) was incubated at 37 °C for 2 h with 1 μM purified replicase in the translation system, supplemented with 0.03 mg/mL streptomycin to preclude protein translation. After incubation, genomic RNA concentrations were determined by RT-qPCR as described above.

### Microscopic observation

Fluorescein isothiocyanate (FITC)-labeled DEX and Alexa Fluor 647 (Alexa)-labeled DEX, both with an average molecular weight of 10 kDa, were purchased from Sigma-Aldrich and Invitrogen, respectively. Fluorescein-labeled replicase was prepared from the HL2-228-derived replicase using the Fluorescein Labeling Kit-NH_2_ (Dojindo Molecular Technologies). To analyze droplet sizes, DEX droplets were prepared with varying DEX and PEG compositions in the presence of the translation system and 0.00375–0.0075 wt% FITC-labeled DEX. To analyze the diffusion of genomic RNA and replicase, droplets were prepared in the same manner with 6.7 nM Cy3-labeled HL2-228, ∼100 nM fluorescein-labeled replicase, and 0.000375 wt% Alexa-labeled DEX. These droplets were gently mixed with four volumes of DEX droplets lacking fluorescently labeled RNA and replicase to obtain the initial droplet populations. After incubation at 37 °C for 0, 2, or 4 h, the droplets were observed at room temperature using an FV3000 confocal laser scanning microscope (Evident) with a 40× oil-immersion objective. FITC and fluorescein were excited at 488 nm and imaged at 500–520 nm; Cy3 was excited at 561 nm and imaged at 570–600 nm; and Alexa Fluor 647 was excited at 640 nm and imaged at 650–750 nm.

Images were analyzed using ImageJ (NIH). For presentation, the contrast of some fluorescence images was adjusted uniformly within each channel, whereas all quantitative analyses were performed using the original, unadjusted images. DEX-derived fluorescent signals with circularity > 0.9 were identified as individual DEX droplets, and their diameter and the mean fluorescence intensity of each fluorophore were recorded. The brightest 50% of droplets based on DEX fluorescence intensity were retained for subsequent analysis. Mean fluorescein and Cy3 intensities outside the droplet regions were used as background values and subtracted from the corresponding replicase and HL2-228 fluorescence intensities within droplets before further analysis. The top 20% fluorescence fraction (T_20_) was calculated as the sum of the genomic RNA or replicase fluorescence intensities of the brightest 20% of droplets divided by that of all droplets. The degree of homogenization (H) was calculated as H = (T_20_ (0 h) – T_20_ (2 h))/(T_20_ (0 h) – 0.2), where 0.2 represents the theoretical value for complete homogenization. To estimate H attributable solely to droplet–droplet coalescence, we calculated droplet volumes assuming spherical droplets and simulated repeated fusion of two randomly selected droplets from the 0-h distribution until the average droplet volume reached that at 2 h, while recording the associated changes in fluorescence intensity distributions. Upon each fusion, fluorescence intensity was updated as the volume-weighted average of the two droplets. The simulation was repeated 100 times, and the mean simulated H was used as the coalescence-dependent H.

To investigate the effect of heterogeneous genomic RNA distribution among DEX droplets on RNA replication dynamics, droplets were prepared as described above with 300 nM Cy3-labeled HL2-228 and 0.000375 wt% Alexa-labeled DEX. These droplets were gently mixed with 4, 19, or 399 volumes of DEX droplets lacking Cy3-labeled RNA to obtain the initial droplet populations. To mimic the transfer experiment under the E1 condition, the 20-fold diluted droplets were incubated at 37 °C for 2 h, after which an aliquot was further diluted 20-fold in the same manner and vortexed for 5 s as in the serial transfer experiments. The initial droplet populations and those after transfer were imaged as described above.

## Data availability

All data supporting the findings of this study are available in the main text or the Supplementary Information.

## Code availability

Custom Python scripts used for droplet image analysis are available at https://github.com/rmizuuchi/rna-evolution-membraneless-compartments.

## Author contributions

R.M. designed the project. S.W. and R.M. performed experiments and analyzed data. N.I. prepared the translation system. R.M. and S.W. wrote the paper with comments from N.I.

## Acknowledgements

We thank Hiroyuki Noji, Takahiro Muraoka, Hidekazu Sono, and Ryoka Kuwabara for helpful discussion. This research was supported by JSPS KAKENHI (25K22442 to R.M.) and JST CREST (JPMJCR19S4 to R.M.).

