## Supplementary Information for "Darwinian evolution of an RNA replicator in membraneless compartments"

*Email: mizuuchi@waseda.jp


**This file includes:**

Supplementary Figs. 1 to 10
Supplementary Tables 1 to 3

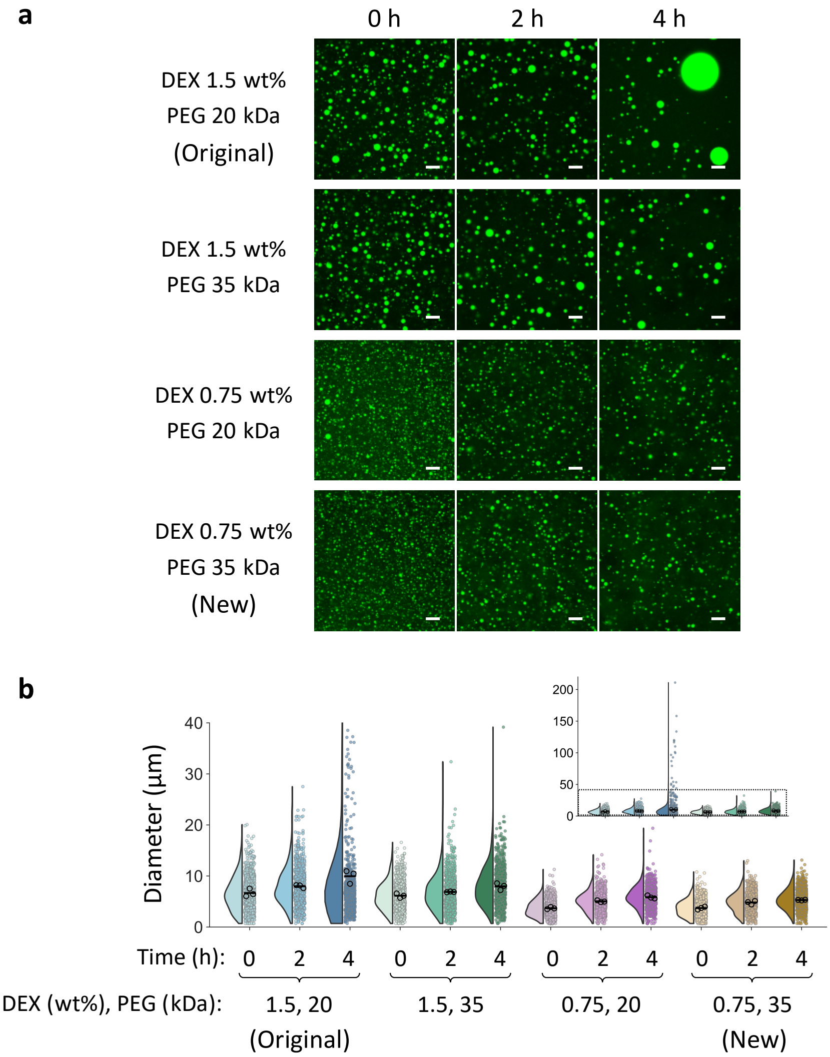


**Supplementary Fig. 1 | Time-dependent increase in DEX droplet size under different DEX and PEG compositions. a**, Representative confocal images of DEX droplets with the original and three modified DEX and PEG compositions after 0, 2, and 4 h incubation at 37 °C. DEX droplets contained FITC-labeled DEX for visualization. Scale bars, 30 μm. Two of the images are also shown in Fig. 4a. **b**, Diameter distributions of DEX droplets with the four distinct compositions during 4 h incubation at 37 °C. Black open circles indicate mean diameters from three independent experiments; black lines indicate the mean of the three experimental means. A total of 900 droplets (300 per experiment) were randomly sampled for each condition except for the original composition at 4 h (754 droplets). The data for the original and new compositions are the same as those shown in Fig. 4b. The inset shows the same distributions over a larger diameter range for the original (1.5 wt% DEX and 20 kDa PEG) and a modified (1.5 wt% DEX and 35 kDa PEG) droplet composition; the dotted box indicates the range shown in the main panel.

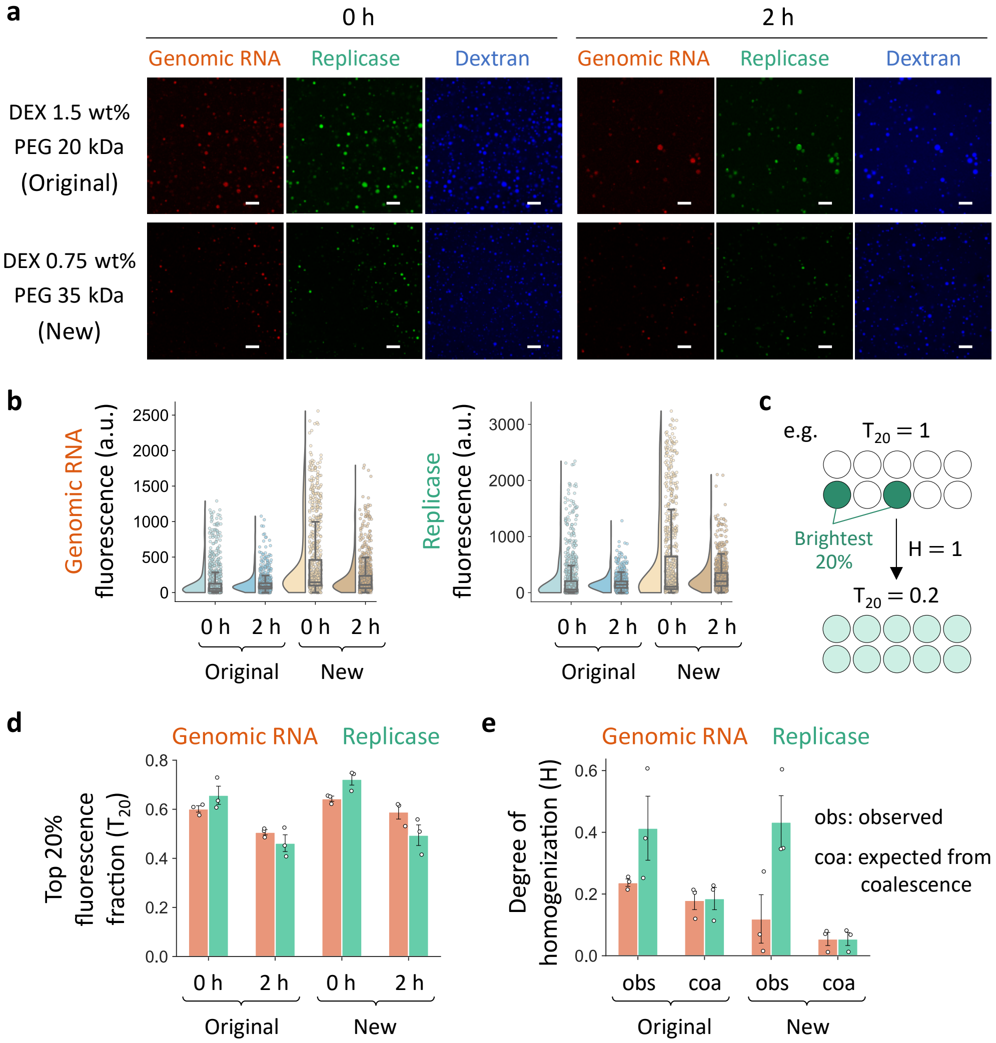


**Supplementary Fig. 2 | Spread of genomic RNA and replicase among DEX droplets.** **a**, The initial droplet population was prepared by mixing 20% droplets containing Cy3-labeled genomic RNA, fluorescein-labeled replicase, and Alexa 647-labeled DEX (Alexa-DEX) with 80% droplets containing only Alexa-DEX. Confocal images show droplets of the original and new compositions after 0 and 2 h incubation at 37 °C. Left, genomic RNA fluorescence (Cy3); middle, replicase fluorescence (fluorescein); right, DEX fluorescence (Alexa 647). Scale bars, 30 μm. **b**, Fluorescence distributions of genomic RNA (left) and replicase (right) among droplets. A total of 900 droplets (300 per experiment) were randomly sampled for each condition, except for the original composition at 2 h (745 droplets). **c**, Schematic of the top 20% fluorescence fraction ($T_{20}$) and the degree of homogenization (H). $T_{20}$ is the fraction of total fluorescence contained in the brightest 20% of droplets, and $H = (T_{20}\ (0\ h) - T_{20}\ (2\ h))/(T_{20}\ (0\ h) - 0.2)$, where 0.2 represents complete homogenization. **d**,**e**, $T_{20}$ (**d**) and H (**e**) for genomic RNA and replicase. In **e**, obs, observed H; coa, H expected from droplet coalescence alone based on droplet volume changes from 0 to 2 h. Error bars indicate mean ± SEM ($n = 3$ independent experiments).

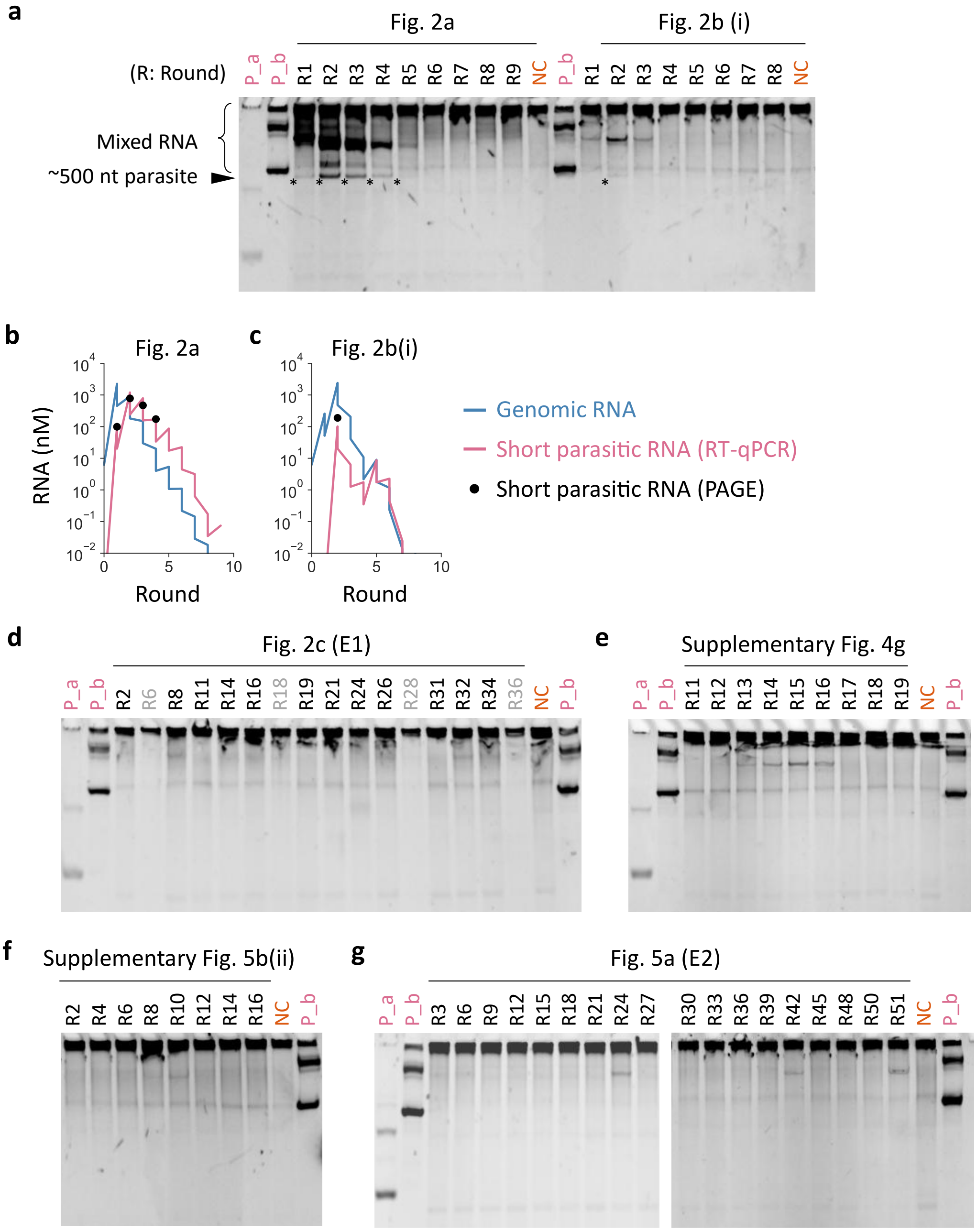


**Supplementary Fig. 3 | Native PAGE of parasitic RNAs during serial transfer experiments.** **a**, RNA mixtures corresponding to Figs. 2a and 2b(i) were electrophoresed. Asterisks indicate ~500-nt parasitic RNA bands quantified for **b**,**c**. P_a and P_b are 514- and 222-nt parasitic RNA controls, respectively. NC is a reaction mixture lacking genomic RNA. “Mixed RNA” indicates unidentified RNA that may include genomic RNA and other parasitic RNA forms such as double-stranded RNA. **b,c**, Quantified parasitic RNA concentrations (black circles) overlaid on Figs. 2a (**b**) and 2b(i) (**c**). **d–g**, RNA mixtures corresponding to Fig. 2c (E1), Supplementary Figs. 4g and 5b(ii), and Fig. 5a (E2), analyzed as in **a**. In **d**, lower RNA amounts were used for rounds 6, 18, 28, and 36.

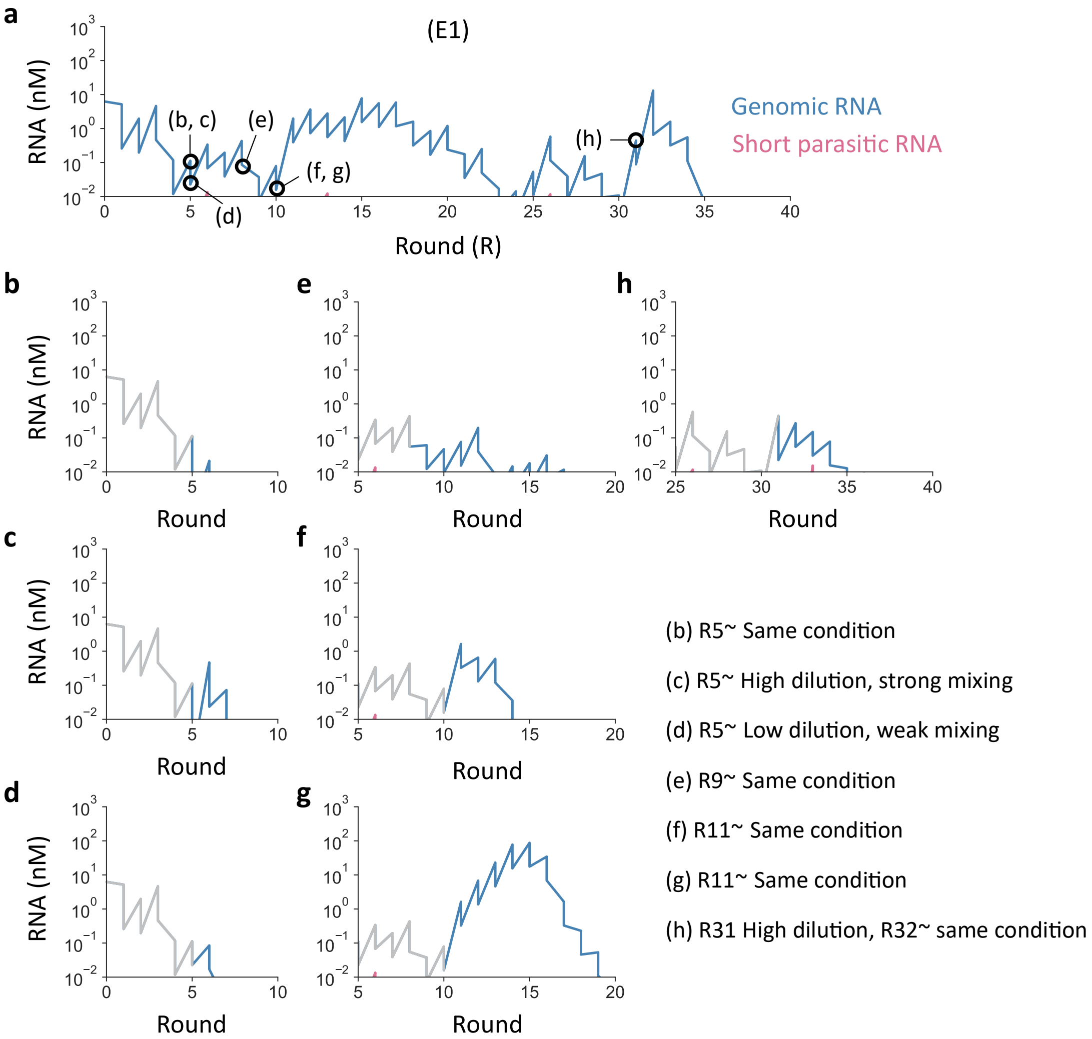


**Supplementary Fig. 4 | RNA replication dynamics in serial transfer experiments extended from E1. a**, E1 trajectory and the points from which additional serial transfer experiments were initiated. **b–h**, Individual serial transfer experiments initiated from the indicated points in **a**. Genomic and short parasitic RNA concentrations (the latter mostly undetected) were measured by RT-qPCR. Blue lines represent the resulting trajectories, whereas gray lines show the corresponding trajectory of E1. The conditions for the extended serial transfers are summarized in the lower right corner. R, round.

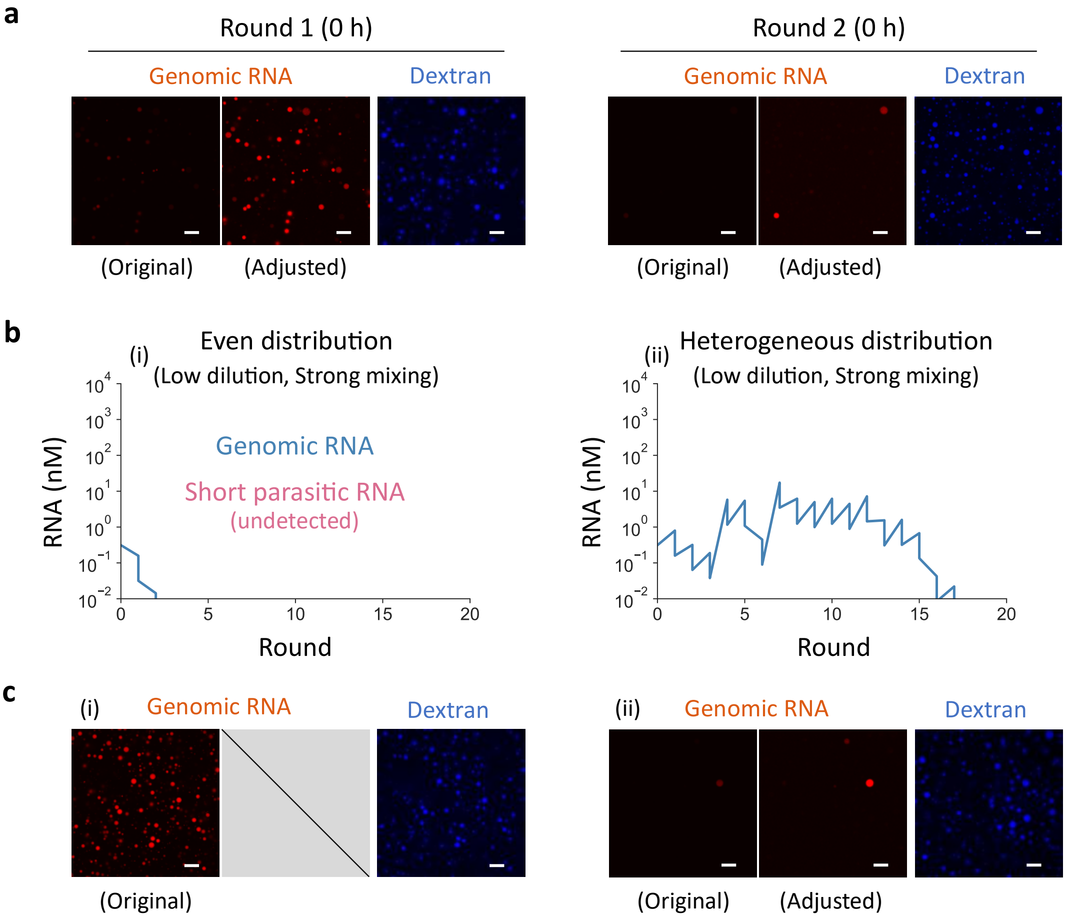



**Supplementary Fig. 5 | Effect of heterogeneous genomic RNA distribution among DEX droplets on RNA replication dynamics.** **a**, Confocal images showing changes in genomic RNA distribution among droplets during the first two rounds of serial transfer under the E1 condition. The initial droplet population was prepared by mixing 5% droplets containing Alexa 647-labeled DEX (Alexa-DEX) and Cy3-labeled genomic RNA with 95% droplets containing only Alexa-DEX. After round 1, the droplets were diluted with fresh droplets containing only Alexa-DEX and vortexed, as in E1. Images were acquired before incubation in each round. Left, genomic RNA fluorescence (Cy3); middle, the same fluorescence after contrast adjustment for visualization; right, DEX fluorescence (Alexa 647). Contrast was adjusted identically for both time points. Scale bars, 30 μm. **b**, Concentration changes of genomic RNA in serial transfer experiments initiated with 0.3 nM genomic RNA distributed homogeneously (left) or heterogeneously (right) among droplets. The heterogeneous RNA distribution was prepared by diluting droplets containing 125 nM genomic RNA with fresh droplets lacking genomic RNA. **c**, Representative confocal images of the initial genomic RNA distributions among droplets. All droplets contained Alexa-DEX, whereas a subset contained Cy3-labeled genomic RNA, prepared as in **b**. The images are presented as in **a**.

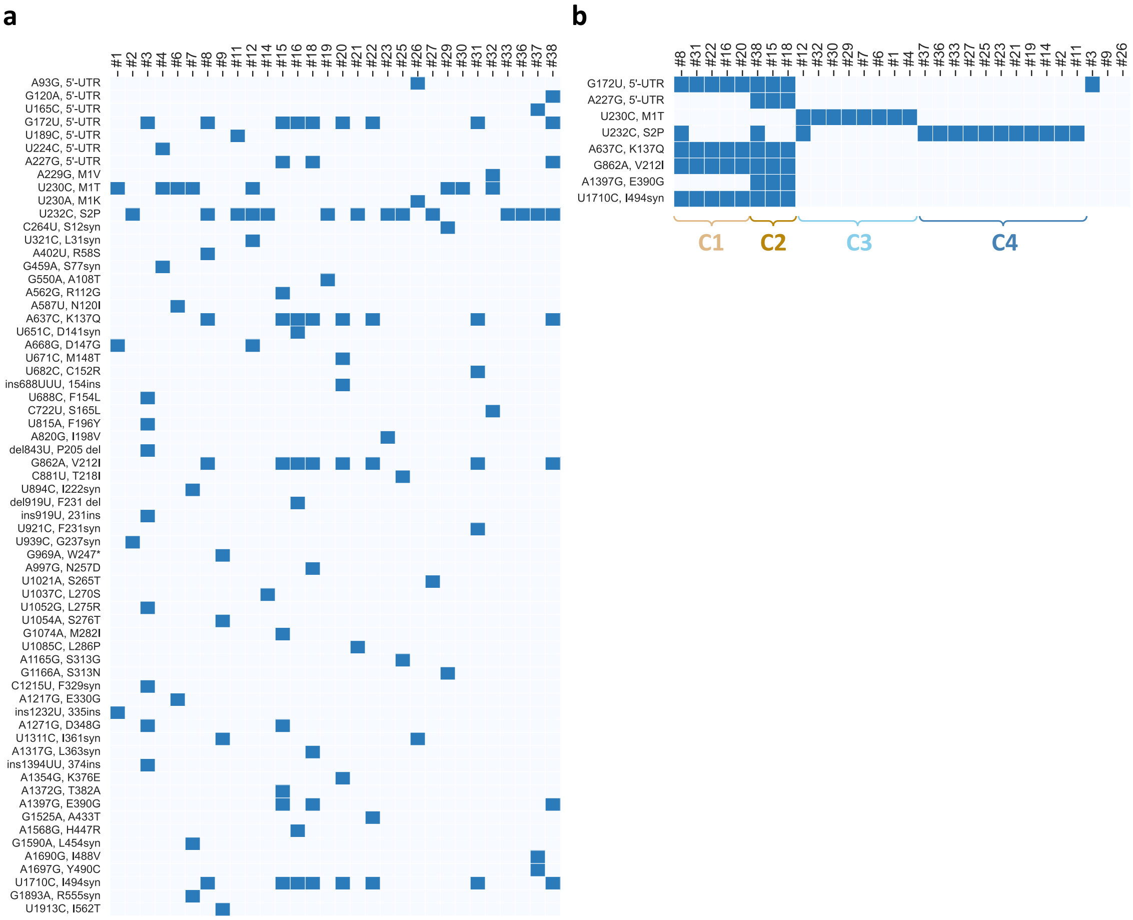


**Supplementary Fig. 6 | Mutations detected in RNA clones from E1. a**, List of all detected mutations. “syn”, “ins”, and “del” in the mutation names denote synonymous mutations, insertions, and deletions, respectively. **b**, List of mutations detected in at least 10% of the clones. Correspondence between the mutations and individual clusters is indicated.

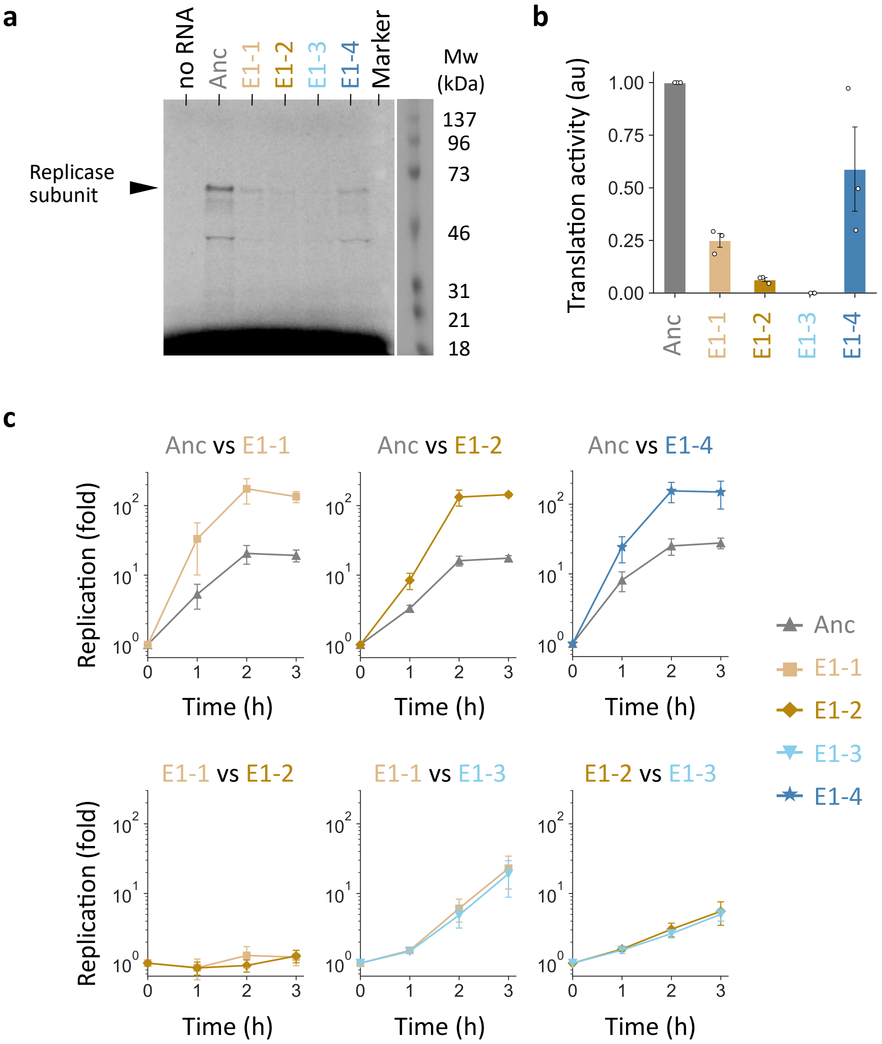


**Supplementary Fig. 7 | Additional characterization of the evolved RNA clones in E1. a**, Translation activity of each clone was analyzed by SDS-PAGE. Each RNA clone (300 nM) was incubated at 37 °C for 2 h with fluorescently labeled lysine tRNA. UTP was excluded to preclude RNA replication. A representative fluorescent gel is shown, with a trimmed white-light image of the same gel (“Marker” lane) on the right to visualize the pre-stained molecular weight (Mw) marker. The expected position of the replicase subunit (~64 kDa) is indicated by the black arrow. **b**, Translation activity was quantified as the amount of synthesized replicase subunit and normalized to the level of Anc. Error bars indicate mean ± SEM ($n = 3$ independent experiments, shown as individual data points). **c**, Translation-coupled replication in competition assays using the two selected RNAs indicated above each panel, representing all pairwise combinations except those shown in Fig. 3e. Each RNA clone (10 nM) was incubated at 37 °C for 3 h, and RNA replication was quantified by RT-qPCR using sequence-specific primers. Error bars indicate mean ± SEM ($n = 3$ independent experiments).

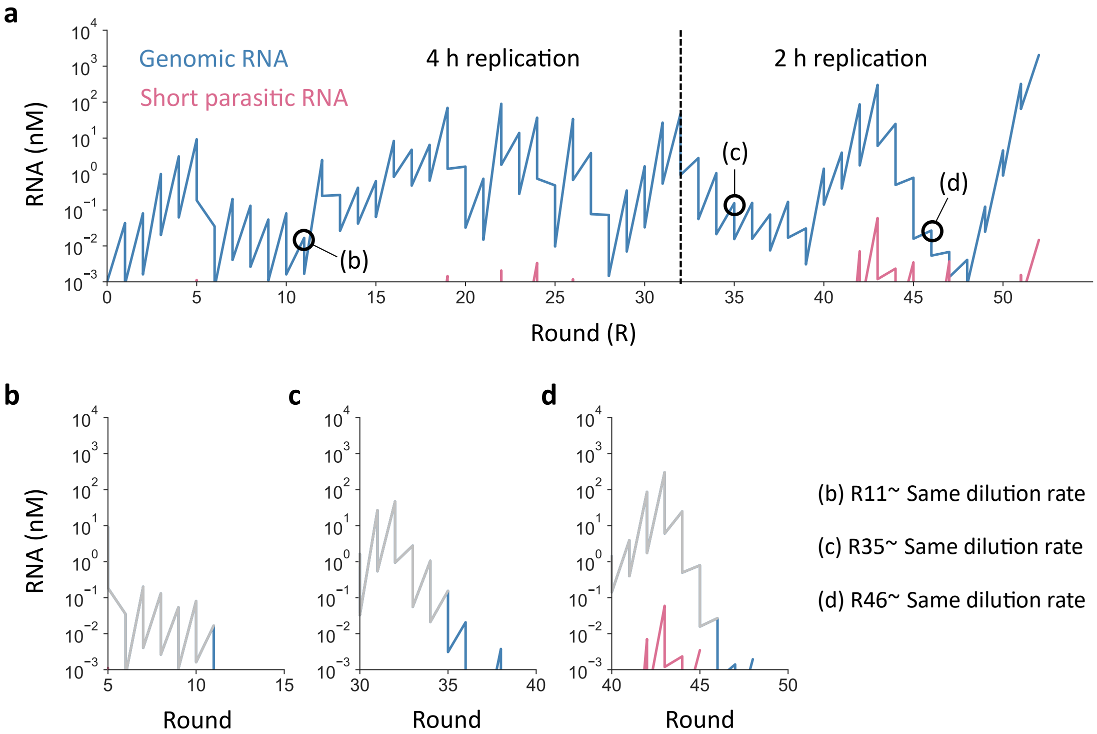


**Supplementary Fig. 8 | RNA replication dynamics in serial transfer experiments extended from E2. a**, E2 trajectory and the points from which additional serial transfer experiments were initiated. **b–d**, Individual serial transfer experiments initiated from the indicated points in **a**. Genomic and short parasitic RNA concentrations (the latter undetected) were measured by RT-qPCR. The dilution was unchanged from that in E2. Blue lines represent the resulting trajectories, whereas gray lines show the corresponding trajectory of E2.

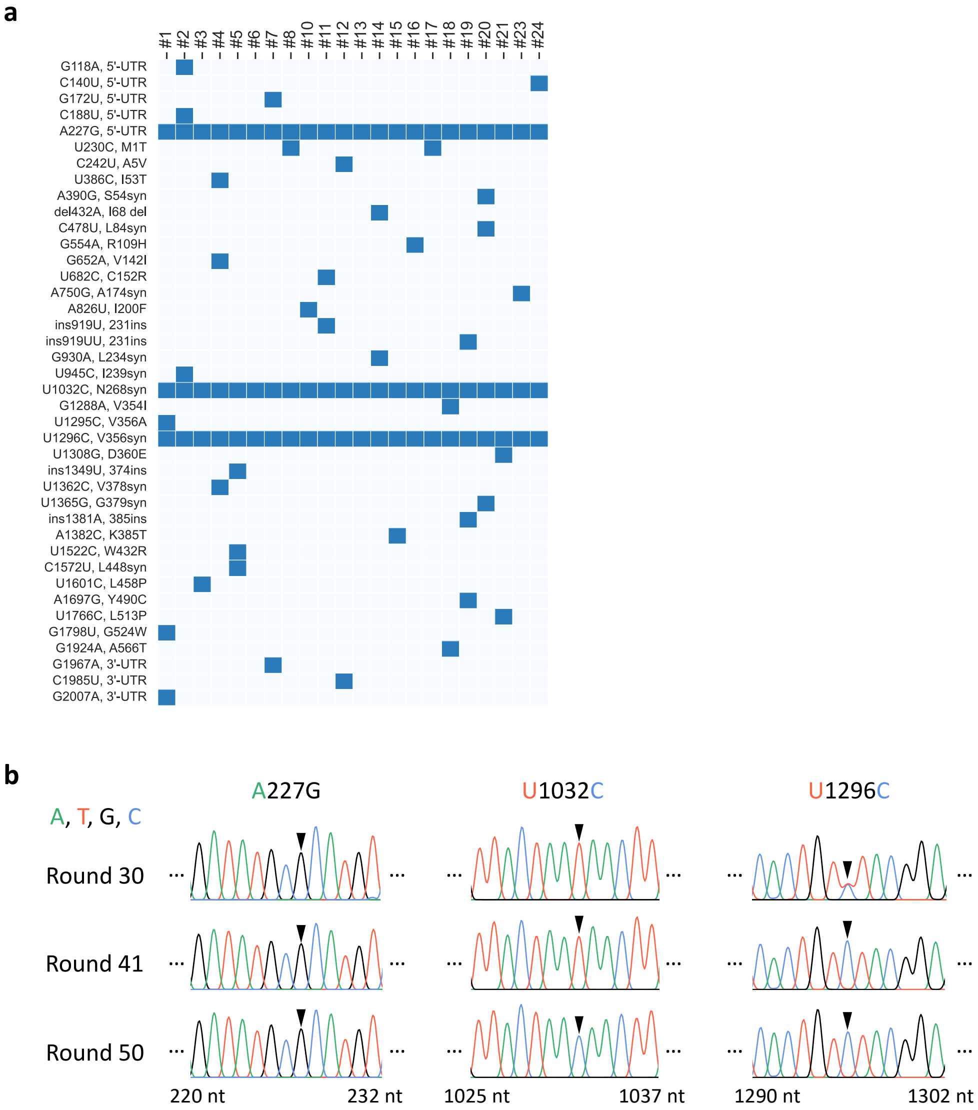


**Supplementary Fig. 9 | Mutations detected in RNA clones and the population from E2. a**, List of all detected mutations. “syn”, “ins”, and “del” in the mutation names denote synonymous mutations, insertions, and deletions, respectively. **b**, Nucleotide sequence chromatograms around the three fixed mutation sites, obtained by population-level Sanger sequencing. Black arrowheads indicate the mutation positions.

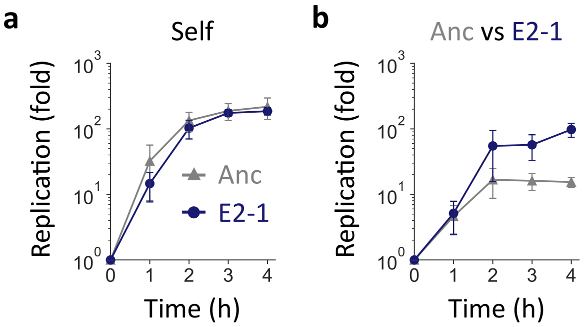


**Supplementary Fig. 10 | Translation-coupled replication of the evolved RNA replicator in E2 in DEX droplets. a**,**b**, Translation-coupled replication of Anc and E2-1 in “New2” DEX droplets, tested individually (**a**) or in a competition assay containing both RNAs (**b**). Each RNA clone (10 nM) was incubated at 37 °C for 4 h, and RNA replication was quantified by RT-qPCR using sequence-specific primers. Error bars indicate mean ± SEM ($n = 3$ independent experiments).

### Supplementary Table 1 | Protein components of the reconstituted translation system

| Name | Concentration (nM) | Names | Concentration (nM) |
| --- | --- | --- | --- |
| Initiation factor 1 | 10000 | Isoleucyl-tRNA synthetase | 148 |
| Initiation factor 2 | 400 | Leucyl-tRNA synthetase | 16.4 |
| Initiation factor 3 | 1960 | Lysyl-tRNA synthetase | 48 |
| Elongation factor G | 440 | Methionyl-tRNA synthetase | 44 |
| Elongation factor Tu | 32000 | Phenylalanyl-tRNA synthetase | 52 |
| Elongation factor Ts | 1320 | Prolyl-tRNA synthetase | 68 |
| Release factor 1 | 19.6 | Seryl-tRNA synthetase | 31.2 |
| Release factor 2 | 19.2 | Threonyl-tRNA synthetase | 33.6 |
| Release factor 3 | 68 | Tryptophanyl-tRNA synthetase | 11.2 |
| Ribosome recycling factor | 1560 | Tyrosyl-tRNA synthetase | 60 |
| Alanyl-tRNA synthetase | 292 | Valyl-tRNA synthetase | 6.8 |
| Arginyl-tRNA synthetase | 12.4 | Methionyl-tRNA formyltransferase | 236 |
| Asparaginyl-tRNA synthetase | 168 | Myokinase | 560 |
| Asparagyl-tRNA synthetase | 48 | Creatine kinase | 100 |
| Cysteinyl-tRNA synthetase | 9.6 | Nucleoside diphosphate kinase | 6.4 |
| Glutaminyl-tRNA synthetase | 24 | Pyrophosphatase | 16.4 |
| Glutamyl-tRNA synthetase | 92 | Trigger factor | 400 |
| Glycyl-tRNA synthetase | 34.4 | ATP-dependent RNA helicase HrpA | 40 |
| Histidyl-tRNA synthetase | 34 | Ribosome | 400 |

All protein components were used at 250% of their standard concentrations in experiments performed without DEX droplets and at 75% in experiments shown in Figs. 4c (New2), 4d, 5a, and Supplementary Fig. 10.

**Supplementary Table 2 | Other components of the reconstituted translation system**

| Name | Concentration |
| --- | --- |
| Tyrosine | 0.3 mM |
| Cysteine | 0.3 mM |
| 18 other amino acids | 0.36 mM each |
| tRNA mix (Roche)* | 1.56 μg/μL |
| ATP | 3.75 mM |
| GTP | 2.5 mM |
| CTP | 1.25 mM |
| UTP | 1.25 mM |
| N-2-Hydroxyethylpiperazine-N'-2-ethanesulfonic acid (pH 7.6) | 100 mM |
| Glutamic acid potassium salt | 70 mM |
| Spermidine | 0.375 mM |
| Magnesium acetate | 9.5 mM |
| Creatine phosphate | 25 mM |
| Dithiothreitol | 6 mM |
| 10-Formyl-5,6,7,8-tetrahydrofolic acid | 10 ng/μl |

The tRNA mix was used at 50% of its standard concentration in experiments shown in Figs. 4c (New2), 4d, 5a, and Supplementary Fig. 10.

### Supplementary Table 3 | List of primers.

**Primers for measuring overall RNA concentrations in serial transfer experiments by quantitative RT-PCR**

| Name | Sequence (5′–3′) | Direction | Description |
| --- | --- | --- | --- |
| Primer 1 | AAGGTCGCGCCTCTCCA | Forward | Used in the serial transfer experiments except E2. Target: genomic RNA |
| Primer 2 | CGCGAAGATGCTGTCTTAGA | Reverse | Used in the serial transfer experiments except E2. Target: genomic RNA |
| Primer 3 | TCGTGCGCTGAAAGAGTTAC | Reverse | Used in E2. Target: genomic RNA |
| Primer 4 | AGGTCTCCGGCTGAATGTG | Forward | Used in all serial transfer experiments. Target: short parasitic RNA |
| Primer 5 | CAAGCCTAACATACACGCTTG | Reverse | Used in all serial transfer experiments. Target: short parasitic RNA |

**Primers for measuring the concentrations of specific RNA clusters in the serial transfer experiment (E1) by quantitative RT-PCR**

| Name | Sequence (5′–3′) | Direction | Target RNA cluster |
| --- | --- | --- | --- |
| (Primer 1) | AAGGTCGCGCCTCTCCA | Forward | All clusters |
| Primer 6 | GCTCGTCGAAAAATAGCCC | Forward | Clusters 1 and 2 |
| Primer 7 | TAAGAAGGAGATATGCACAC | Forward | Cluster 3 |
| Primer 8 | AAGGAGATATGCACATGC | Forward | Cluster 4 |
| (Primer 3) | TCGTGCGCTGAAAGAGTTAC | Reverse | All clusters |
| Primer 9 | CGATCTGTCTTACTGTTCTTAGGTAT | Reverse | Clusters 1 and 2 |
| Primer 10 | GACTGACCATAGGCCAACAG | Reverse | Clusters 3 and 4 |

**Primers for cloning and sequenceing**

| Name | Sequence (5′–3′) | Direction | When the primers were used |
| --- | --- | --- | --- |
| Primer 11 | CCGGAAGGGGGGGACGAGG | Reverse | Reverse transcription and PCR for cDNA preparation |
| Primer 12 | GGGTCACCTCGCGCAGC | Forward | PCR for cDNA preparation |
| Primer 13 | GTGCTTTAACGAACGCTCGTCTC | Forward | Sanger sequencing |
| Primer 14 | GAACGGTTATTCGTTGTTGTAGC | Reverse | Sanger sequencing |
| Primer 15 | GGGCGATTGCCTGACGGTAGTG | Forward | Sanger sequencing |
| Primer 16 | ATACCTGACGGTTACGGTGATG | Forward | Sanger sequencing |

**Primers for measuring RNA concentrations in individual replication experiments**

| Name | Sequence (5′–3′) | Direction | Target RNA |
| --- | --- | --- | --- |
| (Primer 1) | AAGGTCGCGCCTCTCCA | Forward | All RNA clones |
| (Primer 3) | TCGTGCGCTGAAAGAGTTAC | Reverse | All RNA clones |

**Primers for measuring clone-specific RNA concentrations in pairwise competition experiments**

| Name | Sequence (5′–3′) | Direction | Target RNA clone (vs coexisting RNA clone) |
| --- | --- | --- | --- |
| Primer 17 | GCTCGTCGAAAAATAGCCA | Forward | Anc, E1-3, or E1-4 (vs E1-1 or E1-2) |
| Primer 18 | TAAGAAGGAGATATGCACAT | Forward | Anc (vs E1-3) |
| Primer 19 | AAGGAGATATGCACATGT | Forward | Anc (vs E1-4) |
| (Primer 6) | GCTCGTCGAAAAATAGCCC | Forward | E1-1 or E1-2 (vs Anc, E1-3, or E1-4) |
| Primer 20 | CTCTAAGAAGGAGATATGCA | Forward | E1-1 (vs E1-2) |
| Primer 21 | CTCTAAGAAGGAGATATGCG | Forward | E1-2 (vs E1-1) |
| (Primer 7) | TAAGAAGGAGATATGCACAC | Forward | E1-3 (vs Anc or E1-4) |
| (Primer 8) | AAGGAGATATGCACATGC | Forward | E1-4 (vs Anc or E1-3) |
| Primer 22 | CGATCTGTCTTACTGTTCTTAGGTAC | Reverse | Anc, E1-3, or E1-4 (vs E1-1 or E1-2) |
| (Primer 9) | CGATCTGTCTTACTGTTCTTAGGTAT | Reverse | E1-1 or E1-2 (vs Anc, E1-3, or E1-4) |
| (Primer 10) | GACTGACCATAGGCCAACAG | Reverse | Anc (vs E1-3 or E1-4); E1-1 (vs Anc or E1-2); E1-2 (vs Anc or E1-1); E1-3 (vs Anc or E1-4); E1-4 (vs Anc or E1-3) |
| Primer 23 | TCACGAAGGCTCCGTTACTAAT | Forward | Anc (vs E2-1) |
| Primer 24 | TCACGAAGGCTCCGTTACTAAC | Forward | E2-1 (vs Anc) |
| Primer 25 | CGGTAAAATAATATCGTCTCCGTAA | Reverse | Anc (vs E2-1) |
| Primer 26 | CGGTAAAATAATATCGTCTCCGTAG | Reverse | E2-1 (vs Anc) |
